# Oxidative pentose phosphate pathway flux sustains HKDC1 protein stability in hepatocellular carcinoma cells

**DOI:** 10.64898/2026.12.13.773662

**Authors:** Kai Xu, Md Wasim Khan

## Abstract

Hexokinase domain containing 1 (HKDC1) is barely detectable in normal liver but is induced across the spectrum from metabolic dysfunction-associated steatotic liver disease (MASLD) to hepatocellular carcinoma (HCC), where high expression tracks with poor outcome. What sets HKDC1 protein levels in liver tumor cells is unknown. Here we show that glucose withdrawal shortens the half-life of HKDC1 in HCC cell lines from more than 9 hours to under 2 hours without lowering its mRNA, and that the loss is prevented by proteasome inhibitors but not by inhibitors of autophagy. In an HKDC1 interactome screen the E3 ligase HUWE1 was the only ligase that remained significant after multiple-testing correction, and HUWE1 knockdown or inhibition restored roughly half of the lost protein and reduced ubiquitin conjugation to HKDC1.

The glucose analogue 2-deoxyglucose did not protect HKDC1, which argues against a model in which glucose occupancy alone stabilizes the protein in these cells. Stability instead required hexokinase activity and flux through the oxidative pentose phosphate pathway. Knockdown or pharmacologic inhibition of glucose-6-phosphate dehydrogenase (G6PD) destabilized HKDC1 in glucose-replete cells, and this loss was reversed by proteasome inhibition or HUWE1 knockdown. Knockdown of PGLS, the enzyme that consumes 6-phosphogluconolactone (6-PGL), preserved HKDC1 in the absence of glucose. Neither NADPH depletion nor reactive oxygen species followed HKDC1 loss across conditions. These data identify oxidative PPP activity as a determinant of HKDC1 stability in HCC cells and nominate 6-PGL, or flux through the G6PD-PGLS step, as the relevant signal, a possibility that remains to be tested by direct measurement.

## Introduction

Hepatocellular carcinoma (HCC) is among the leading causes of cancer death worldwide, and a growing share of cases now arise in livers damaged by metabolic dysfunction-associated steatotic liver disease (MASLD) and its inflammatory form, metabolic dysfunction-associated steatohepatitis (MASH). Tumors that develop in this setting grow in a metabolically altered tissue that differs from the virus-driven disease that dominated earlier decades. Finding molecular dependencies that are tied to that altered state, and that are largely absent from healthy liver, is therefore a practical goal as well as an interesting biological problem.

Hexokinase domain containing 1 (HKDC1) fits that description. It was identified as a fifth hexokinase-like protein with low but real glucose-phosphorylating activity (1,2,3). In healthy adult liver it is expressed at very low levels, in contrast to glucokinase, the dominant hepatic hexokinase (1). Expression rises with disease severity: HKDC1 is higher in the livers of patients with advanced NAFLD and in mice fed diets that cause hepatic inflammation and fibrosis (1), and it correlates with pathology in women with MASH, while liver-specific deletion protected female mice from Western diet-induced obesity, glucose intolerance and MASH features (4). In HCC, HKDC1 is overexpressed relative to adjacent tissue, and high expression is associated with shorter survival and more aggressive disease (5,6).

The functional literature points the same way. In hepatocytes, overexpression of HKDC1 lowers glycolytic capacity and maximal mitochondrial respiration and alters mitochondrial dynamics (1), and sustained overexpression in mouse liver enlarges hepatocytes and increases their proliferative capacity (7). In liver cancer cells, HKDC1 acts at the mitochondria to shape glucose flux, and loss of HKDC1, or of its mitochondrial interaction, halts tumor development and progression (6). HKDC1 has also been linked to tumor immune evasion, through an interaction with STAT1 that supports PD-L1 expression (8), and to the sequestration of prohibitin 2 (PHB2), which relieves PHB2-mediated suppression of SP1 target genes (9). HKDC1 is thus a multifunctional, tumor-enriched protein, and its abundance is likely to matter for each of these activities. Yet how HKDC1 protein levels are controlled in HCC has not been examined.

One answer was offered recently in lung cancer. Liu and colleagues reported that HKDC1 behaves as a glucose sensor: a C-terminal region (residues 751 to 917), in which Ser896 influences ubiquitination of Lys620, determines whether HKDC1 is stable or degraded as glucose changes (9). In that model, glucose occupancy of the protein is what protects it. Whether the same logic applies in HCC is not obvious. Hepatocellular carcinoma cells reroute glucose extensively, and the liver is an organ in which glucose phosphorylation, storage and oxidation are tightly coupled.

The oxidative pentose phosphate pathway (PPP) is one branch worth considering. Its first enzyme, glucose-6-phosphate dehydrogenase (G6PD), is frequently elevated in HCC and supports tumor growth (10). Its first product, 6-phosphogluconolactone (6-PGL), is not simply a passing intermediate; its isomer γ-6-PGL has been reported to bind Src and inhibit PP2A, which feeds back on AMPK signaling (11). If oxidative PPP output carries information of this kind, it could in principle report on glucose handling to proteins that need to know about it.

We therefore asked how glucose availability controls HKDC1 protein in HCC cells. We find that glucose withdrawal triggers rapid, proteasome-dependent turnover of HKDC1, that the E3 ligase HUWE1 contributes to this turnover, and that HKDC1 stability depends on hexokinase activity and on oxidative PPP flux at the G6PD-PGLS step rather than on glucose occupancy alone. NADPH and reactive oxygen species did not explain the effect. We propose 6-PGL as the most likely candidate for the stabilizing signal, and we state plainly what remains untested.

## Results

### HKDC1 protein tracks glucose availability in HCC cells

Four canonical hexokinases are found in human tissues. In our HCC lines, HK2 and HKDC1 are the main isoforms, with HK1 and HK4 at negligible levels (Supplementary Fig. S1A). Because HKDC1 is induced during liver disease and is nearly absent from normal hepatocytes, we asked whether the nutrient environment affects its abundance. We began with glucose, which varies widely within tumors. HepG2 cells were grown for 48 hours in medium containing 2, 5, 10 or 25 mM glucose, with 5 mM taken as the reference for normal blood glucose. HKDC1 protein was lower at 2 mM than at 5 mM and clearly higher at 25 mM (Fig. 1A). HK2 protein did not change across the range (Fig. 1A), and HKDC1 mRNA was the same at every concentration (Fig. 1B). Glucose therefore adjusts HKDC1 after transcription, and it does so for HKDC1 and not for HK2. We next withdrew glucose completely from three HCC lines (HepG2, Hep3B2 and SNU485). HKDC1 protein was strongly reduced within 6 hours in all three (Fig. 1C), with no change in HKDC1 mRNA (Fig. 1D). HK2 protein and mRNA were unaffected (Fig. 1C,D). Cell viability stayed above 70% between 2 and 16 hours of starvation and fell to about 60% only at 24 hours (Supplementary Fig. S1B), so the protein loss is not a by-product of cell death. The effect was also reversible. HepG2 cells starved for 6 hours and then returned to medium with a range of glucose concentrations for 16 hours regained HKDC1 fully at 2 mM glucose (Fig. 1E).

**Figure 1.**
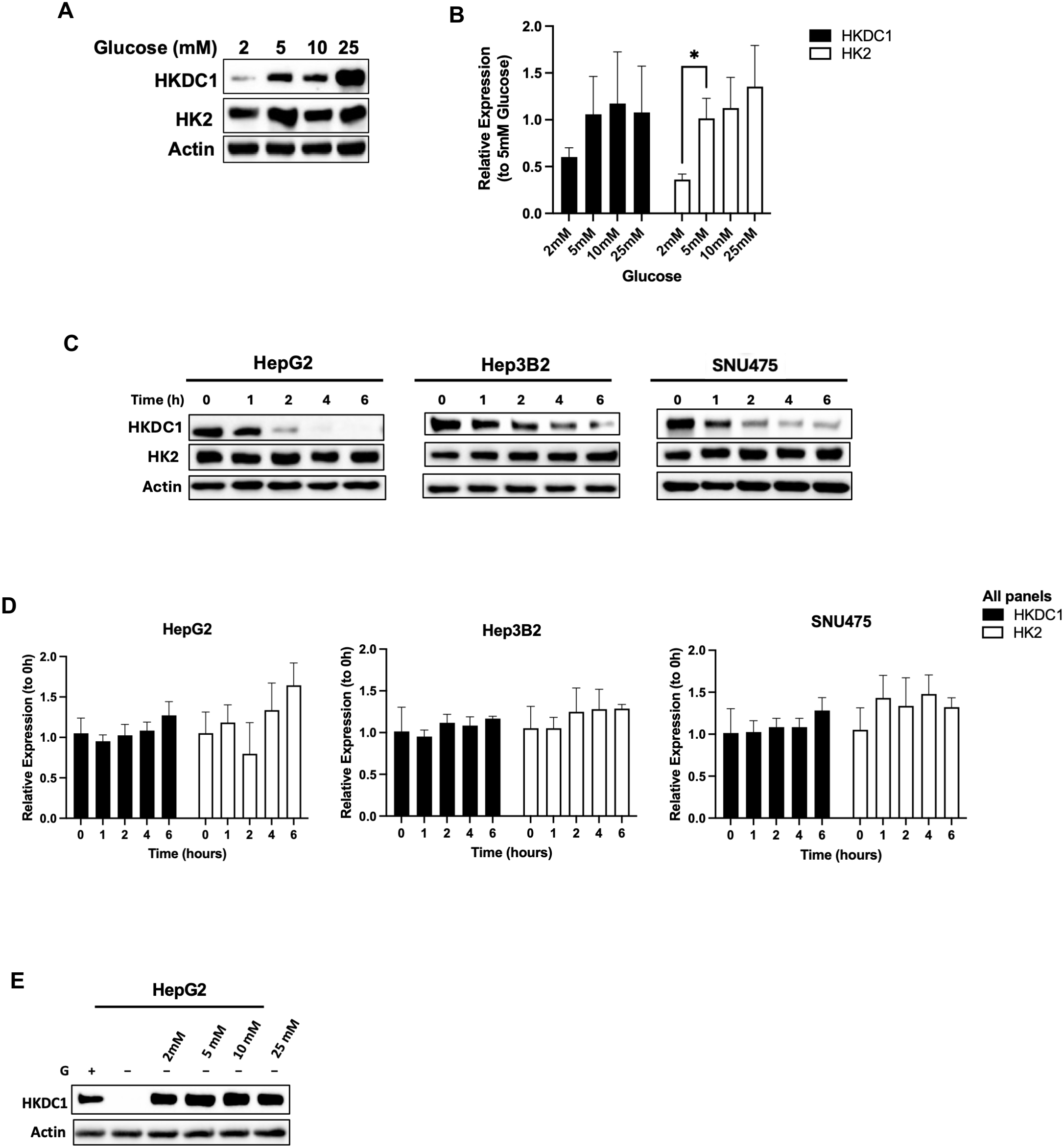
Glucose controls HKDC1 protein abundance in HCC cells. (A) Immunoblot of HKDC1 and HK2 in HepG2 cells grown for 48 hours in medium containing 2, 5, 10 or 25 mM glucose, with quantification relative to 5 mM (loading control actin,). (B) HKDC1 mRNA in the same cells, measured by RT-qPCR (n=3). (C) HKDC1 and HK2 protein in HepG2, Hep3B2 and SNU475 cells after glucose withdrawal for the indicated times. (D) HKDC1 and HK2 mRNA under the same conditions. (E) HKDC1 protein in HepG2 cells starved for 6 hours and then returned to medium with the indicated glucose concentrations for 16 hours. Data were analyzed by two-way ANOVA? for 1B and two-way ANOVA with Tukey correction for 1D. *p < 0.05. Black bar = HKDC1 mRNA, white bar = HK2 mRNA. G =glucose.

To see how far this behavior extends, we tested lung (H358, H460), colorectal (LS174T, HCT116), pancreatic (AsPC-1, MIA PaCa-2, Panc-1) and breast (BT20, T47D, MCF7, MDA-MB-231, HCC1143) cancer lines. Glucose withdrawal reduced HKDC1 in both lung lines, both colorectal lines and AsPC-1 cells. HKDC1 was unchanged in all five breast lines and in MIA PaCa-2 and Panc-1 cells (Supplementary Fig. S1C). The response is therefore shared by several cancer types but is not universal.

### Glucose withdrawal shortens HKDC1 half-life

To ask whether glucose acts on synthesis or on turnover, we performed cycloheximide chase assays in HepG2, Hep3B2 and SNU485 cells. In glucose-replete HepG2 cells HKDC1 was stable, with a half-life longer than 9 hours (Fig. 2A,B). After glucose withdrawal the protein began to disappear within 1 hour and reached its lowest level by 1.5 to 2 hours, depending on the line (Supplementary Fig. S2A,B). Glucose availability thus sets HKDC1 abundance mainly by controlling how long the protein survives.

**Figure 2.**
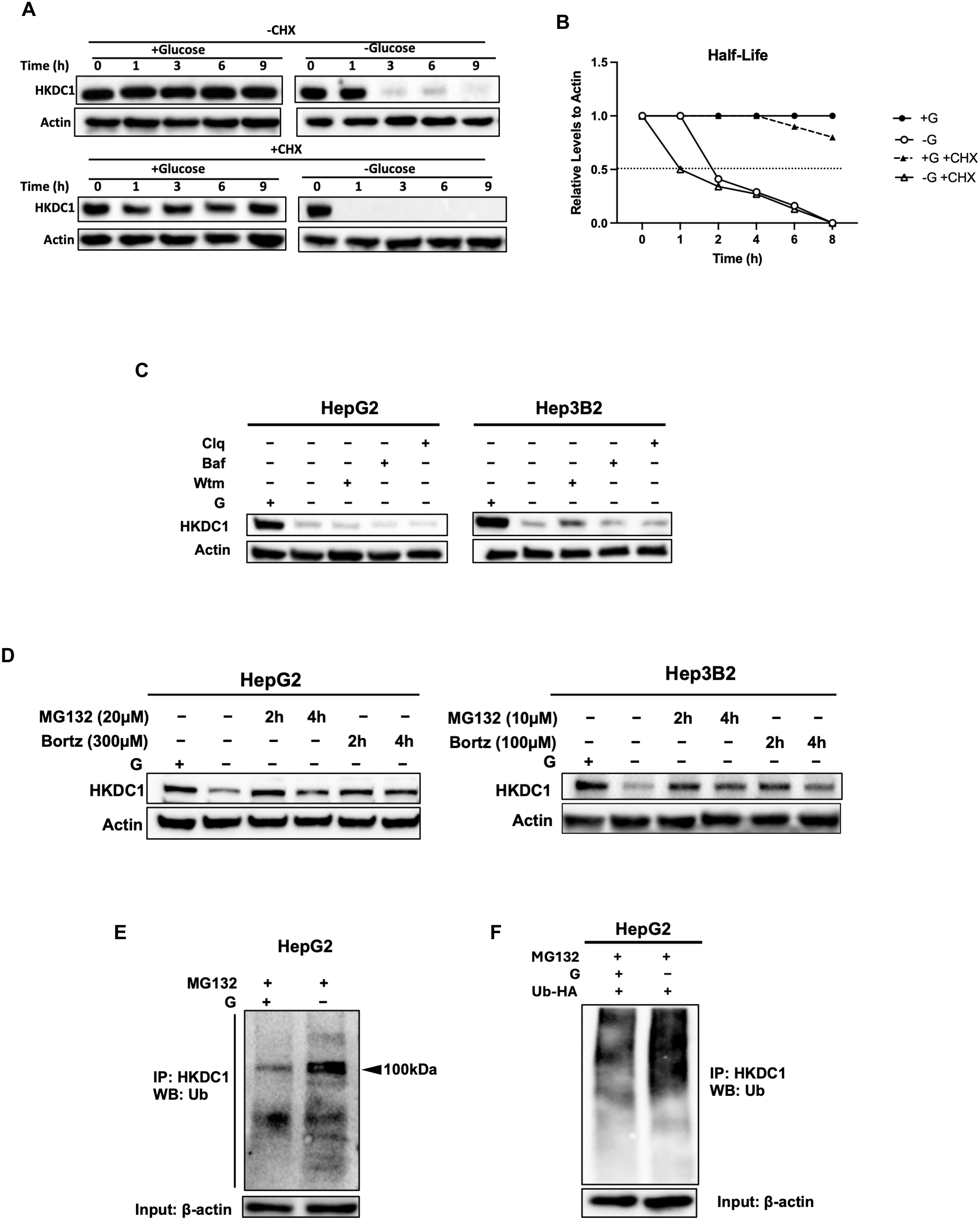
Glucose withdrawal shortens HKDC1 half-life and routes HKDC1 to the proteasome. (A,B) Cycloheximide (50µg/mL) chase of HKDC1 in glucose-replete or free HepG2 cells up to 9 hours, with quantification (n=1). (C) HKDC1 in glucose-starved HepG2 cells treated with Wortmannin, bafilomycin A1 or chloroquine. (D) HKDC1 in HepG2 and Hep3B2 cells starved for 2 or 4 hours with MG132 or bortezomib. (E) Ubiquitin immunoblot of HKDC1 immunoprecipitates from HepG2 cells under the indicated glucose and MG132 conditions. (F) Anti-HA immunoblot of HKDC1 immunoprecipitates from HepG2 cells expressing HA-ubiquitin, in glucose-replete or glucose-free medium. Solid line with solid circle = +G; Solid line with empty circle = −G; dotted line with solid triangle = +G + CHX, dotted line with empty triangle = −G + CHX. CHX = cycloheximide, Clq = Chloroquine, Baf = Bafilomycin A1, Wtm = Wortmannin, Bortz = Bortezomib, G = glucose, Ub = human ubiquitin.

### HKDC1 is lost through the proteasome, not through autophagy

Cells clear proteins mainly by autophagy or through the ubiquitin-proteasome system. We tested autophagy first. Wortmannin, which blocks early autophagosome formation, and bafilomycin A1 or chloroquine, which block late autophagosome-lysosome steps, all failed to restore HKDC1 in glucose-starved cells (Fig. 2C). Canonical autophagy markers were also not appreciably induced after 6 hours of starvation (Supplementary Fig. S2C).

Proteasome inhibition behaved differently. MG132 and bortezomib restored HKDC1 in both HepG2 and Hep3B2 cells after 2 hours of glucose withdrawal (Fig. 2D), and epoxomicin gave a similar result (Supplementary Fig. S2D). Rescue was partial at 4 hours (Fig. 2D). We did not test why, but sustained proteasome inhibition is itself a stress, and the cells may also have a high basal proteasome load. Immunoprecipitation of HKDC1 from starved HepG2 cells treated with MG132, followed by blotting for ubiquitin, revealed a high molecular weight ubiquitin signal above 100 kDa (Fig. 2E). When HA-tagged ubiquitin was expressed and HKDC1 was immunoprecipitated, the HA signal was stronger in starved cells than in glucose-replete cells (Fig. 2F). Glucose withdrawal therefore promotes ubiquitination of HKDC1 and its delivery to the proteasome, independent of autophagy.

### HUWE1 contributes to HKDC1 ubiquitination and loss

To look for the responsible E3 ligase, we overexpressed FLAG-tagged HKDC1 in Huh7 cells, which express little endogenous HKDC1, and compared HKDC1 immunoprecipitates from glucose-replete and glucose-deprived cells by mass spectrometry, in triplicate. Of the E3 ligases detected, HUWE1 was the only one that remained significant after correction for multiple comparisons. It was enriched 2.22-fold under starvation (145 peptides; p = 8.96 × 10^−^□; adjusted p = 3.81 × 10^−2^; Supplementary Table S1). Because the amount of HKDC1 recovered fell under starvation (fold change 0.56), HUWE1 enrichment relative to the bait was about 4-fold. Proteasome 19S subunits, ubiquitin (UBA52), VCP and UBXN1 were also enriched in the starved pulldown (Supplementary Table S1), which fits a substrate on its way to the proteasome.

We then tested HUWE1 functionally. Knockdown of HUWE1 by siRNA, or treatment with a HUWE1 inhibitor (HUWE1i), restored HKDC1 in glucose-starved HepG2 and Hep3B2 cells (Fig. 3A). The same was true in Huh7 cells expressing FLAG-HKDC1 (Fig. 3A), so the effect is not limited to one line or to endogenous protein. In each case HKDC1 returned to roughly half of its glucose-replete level. By qPCR, HUWE1 mRNA fell by about 90% in HepG2 cells but only about 45% in Hep3B2 cells (Fig. 3B). We did not measure HUWE1 protein after knockdown, so we cannot tell how much of the incomplete rescue reflects incomplete depletion and how much reflects other ligases.

**Figure 3.**
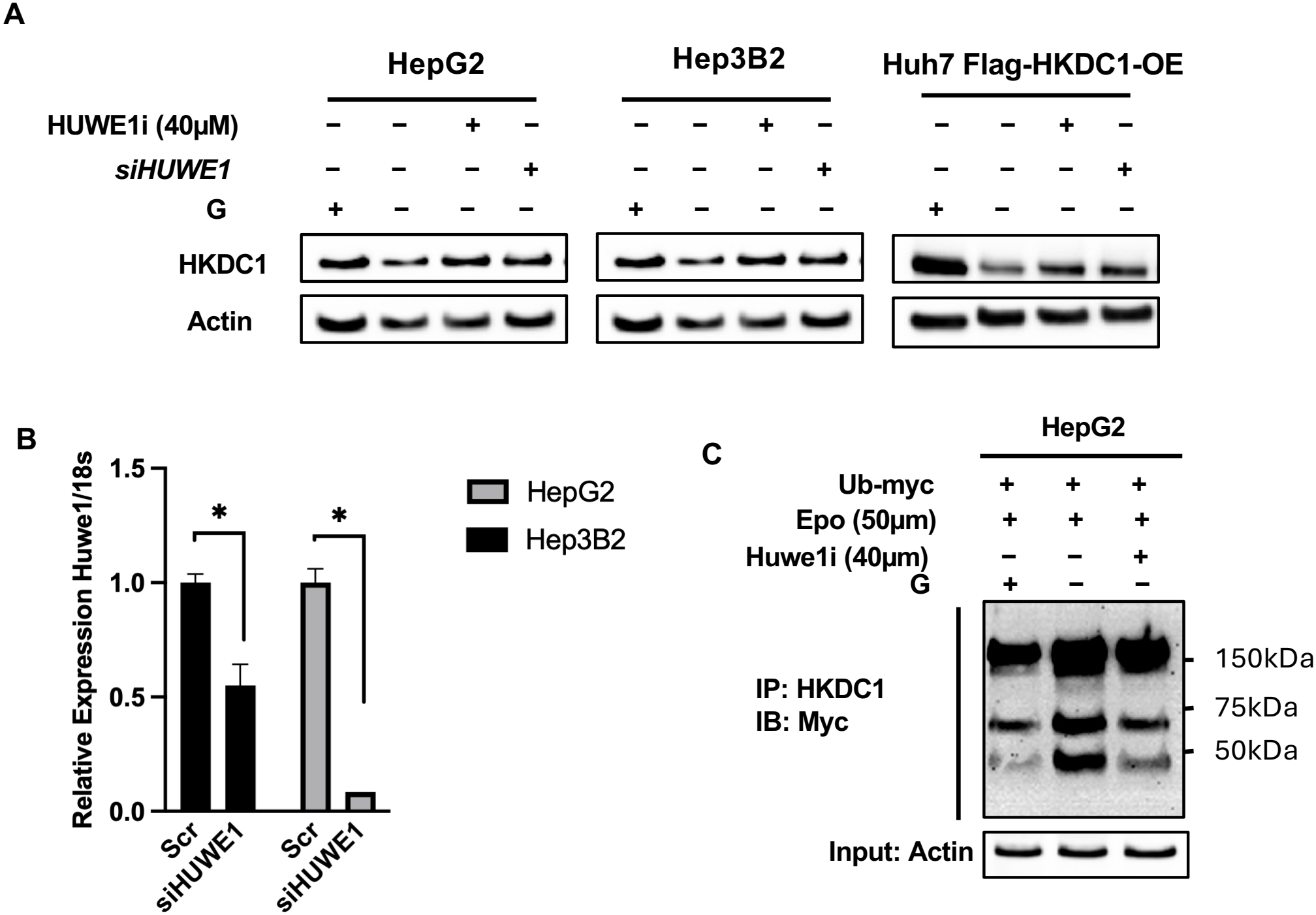
HUWE1 contributes to starvation-induced HKDC1 ubiquitination and loss. (A) HKDC1 in HepG2, Hep3B2 and FLAG-HKDC1-expressing Huh7 cells under glucose withdrawal after HUWE1 siRNA or HUWE1 inhibitor (HUWE1i 40µM) treatment for 6 hours. (B) HUWE1 mRNA by RT-qPCR after siRNA in HepG2 and Hep3B2 cells. (C) Ubiquitin-conjugated HKDC1 after 2 hours of glucose withdrawal, detected by anti-Myc blotting of HKDC1 immunoprecipitates from cells expressing Myc-ubiquitin and treated with epoxomicin(50 µM). Lane 1, glucose-replete; lane 2, glucose-free; lane 3, glucose-free with HUWE1i(40 µM). G = glucose.

We next asked whether HUWE1 activity affects ubiquitin conjugation to HKDC1. Cells expressing Myc-tagged ubiquitin were treated with epoxomicin to preserve modified species, and HKDC1 was immunoprecipitated under denaturing conditions. After 2 hours of glucose withdrawal the amount of ubiquitin-conjugated HKDC1 was higher than in glucose-replete cells, and HUWE1 inhibition lowered it toward the glucose-replete level (Fig. 3C). This change appears at 2 hours, before the bulk loss of HKDC1 at 6 hours (Fig. 1C) and during the interval of fastest turnover in the chase experiments (Fig. 2; Supplementary Fig. S2A,B). The order of events fits ubiquitination preceding clearance. Because the HKDC1 ubiquitin signal in this experiment resolved as discrete bands rather than a smear, we describe it as ubiquitin-conjugated HKDC1 and do not draw conclusions about chain type or length. Inhibition of the deubiquitinase USP30, a mitochondrial enzyme that could in principle counter this process, had no effect on HKDC1 under starvation (Supplementary Fig. S2E).

### Stress-response pathways do not mediate HKDC1 loss

Glucose withdrawal engages several adaptive pathways, and some have been linked to HKDC1 in earlier work. We tested whether any of them is needed for HKDC1 loss.

Withdrawal induced a canonical ER stress response, with increased PERK, ATF4 and CHOP protein and mRNA that rose as HKDC1 fell (Supplementary Fig. S3A). That timing invites a causal reading, but inhibiting PERK did not rescue HKDC1 in starved cells, and activating PERK in glucose-replete cells did not lower it (Supplementary Fig. S3B).

We have reported that HKDC1 influences AKT signaling in HCC ^1^, so feedback from AKT to HKDC1 was a reasonable possibility. AKT phosphorylation at Ser473 rose transiently during the first 1 to 2 hours of starvation in HepG2 and Hep3B2 cells, while mTOR activity, judged by phosphorylation of mTOR (Ser2448) and S6 (Ser235/236), declined steadily (Supplementary Fig. S3C). Neither the AKT inhibitor MK2206 nor the mTOR inhibitor Torin1 prevented HKDC1 loss, even though both reduced the expected phosphorylation targets (Supplementary Fig. S3D).

AMPK is activated by glucose withdrawal, and its phosphorylation at Thr172 rose with kinetics that mirrored the decline in HKDC1 (Supplementary Fig. S3E). Knockdown of AMPK and treatment with the AMPK inhibitor BAY-3827 (10 and 20 µM in Hep3B2 cells) both failed to rescue HKDC1 (Supplementary Fig. S3F,G). Together, these experiments rule out PERK, AKT, mTOR and AMPK as required intermediaries.

### Hexokinase-generated glucose-6-phosphate, not glucose occupancy, is required

The model proposed by Liu et al. in lung cancer holds that glucose binding to the C-terminal region of HKDC1 stabilizes it, independent of further metabolism, and that the non-metabolizable analogue 2-deoxyglucose (2-DG) prevents degradation in A549 cells (9). We tested this in HCC cells. Blocking glucose uptake with fasentin in glucose-containing medium did not maintain HKDC1 (Supplementary Fig. S4A), so glucose must enter the cell to protect the protein. 2-DG, which is phosphorylated by hexokinase to 2-deoxyglucose-6-phosphate but is not a substrate for G6PD, also failed to preserve HKDC1 in HepG2 and Hep3B2 cells (Fig. 4A). In these cells, then, intracellular glucose occupancy alone is not sufficient.

**Figure 4.**
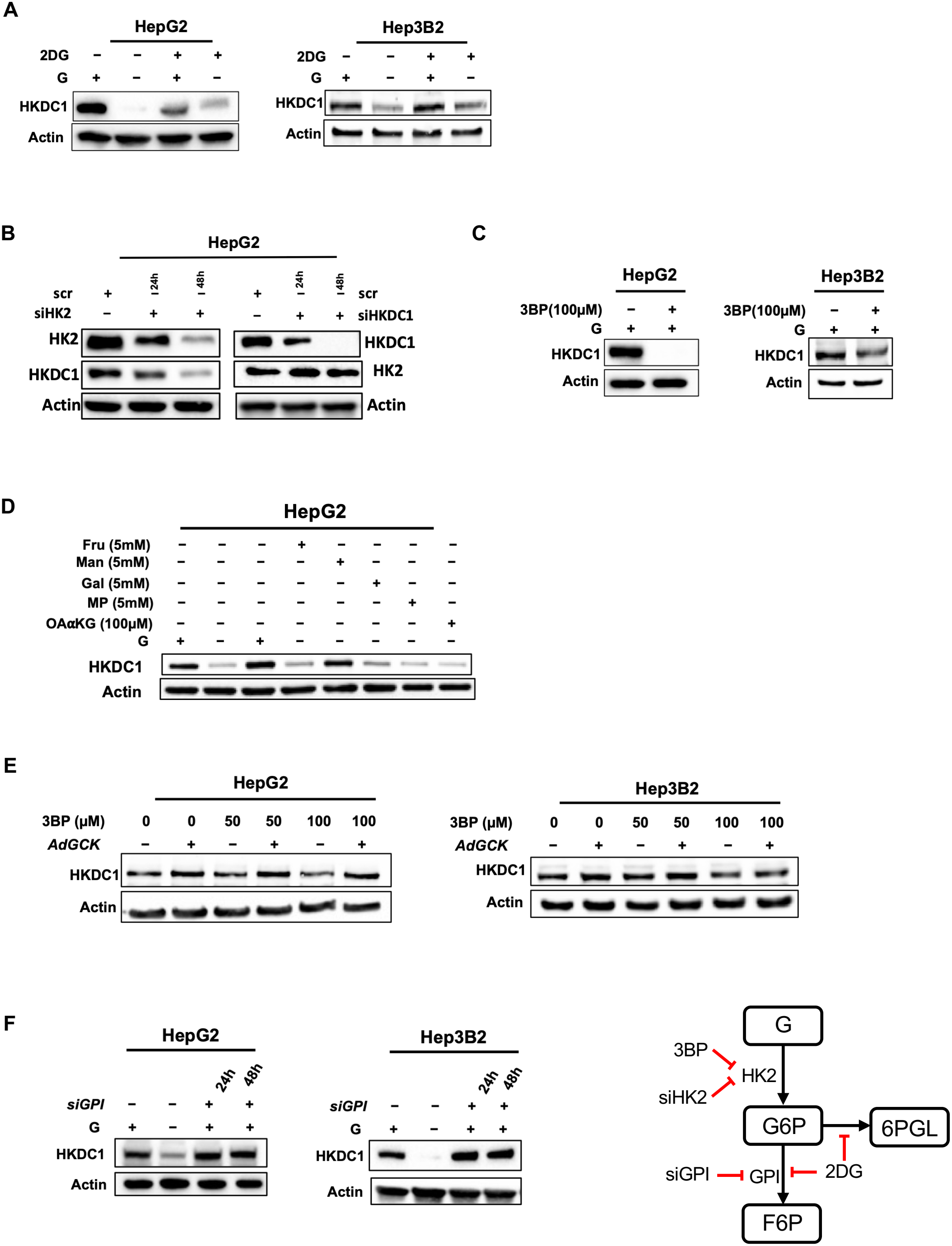
Hexokinase-generated glucose-6-phosphate is required for HKDC1 stability. (A) HKDC1 in HepG2 and Hep3B2 cells treated with 2-deoxyglucose (2-DG, 5 mM) under glucose withdrawal. (B) HKDC1 after HK2 knockdown in glucose-replete HepG2 cells. (C) HKDC1 and HK2 after 3-bromopyruvate (3-BP, 100 µM) treatment or HKDC1 knockdown. (D) HKDC1 in glucose-deprived HepG2 and Hep3B2 cells supplemented with fructose(5 mM), mannose(5 mM), galactose(5 mM), methyl pyruvate(5 mM), or cell-permeable α-ketoglutarate(100 µM). (E) HKDC1 in cells overexpressing GCK, with or without 3-BP(50 or 100 µM). (F) HKDC1 after GPI knockdown in glucose-replete and glucose-deprived cells at 24 and 48 hours.). G= glucose 2DG= 2-Deoxy-D-glucose, Scr = Scramble siRNA, 3BP = 3-bromopyruvate, Fru = Fructose, Man = Mannose, Gal = Galactose, MP = methyl pyruvate, OAaKG = Octyl-α-KG. AdGCK = adenovirus overexpression of GCK, GPI= glucose-6-phosphate isomerase.

The hexokinase reaction appeared to be the necessary step. Knockdown of HK2 in HepG2 cells destabilized HKDC1 despite glucose in the medium (Fig. 4B), as did inhibition of hexokinase with 3-bromopyruvate (3-BP; Fig. 4C). Knockdown of HKDC1 did not change HK2 protein (Fig. 4C), so the relationship runs one way.

We tried to restore the signal in glucose-free medium with other sugars and metabolites. Of fructose, galactose, methyl pyruvate, cell-permeable α-ketoglutarate and mannose, only mannose rescued HKDC1 in glucose-deprived HepG2 and Hep3B2 cells (Fig. 4D). The failure of fructose and galactose is consistent with the lack of their entry enzymes in these cells: KHK-C is replaced by the inactive KHK-A splice form in HCC, and GALK1 expression is negligible (Supplementary Fig. S4C). Methyl pyruvate and α-ketoglutarate enter metabolism downstream of glucose-6-phosphate (G6P) and cannot supply it. Co-treatment with 3-BP abolished the effect of mannose (Supplementary Fig. S4D), which places hexokinase-mediated phosphorylation of mannose upstream of its action.

HK2 and HKDC1 are the only hexokinases expressed at meaningful levels in these cells (Supplementary Fig. S1A, S4C), so we asked whether the requirement is specific to HK2. We overexpressed glucokinase (GCK) in HepG2 and Hep3B2 cells while suppressing endogenous hexokinase activity with 3-BP. HKDC1 was maintained in GCK-expressing cells at levels well above those in 3-BP-treated control cells (Fig. 4E). Hexokinase activity, and the G6P it produces, is what counts, not a particular isoform.

Finally, we asked whether the signal comes from glycolysis downstream of G6P or from a branch off it. Iodoacetamide, which blocks GAPDH and stops glycolysis at the triose phosphate stage, did not destabilize HKDC1 in glucose-replete cells (Supplementary Fig. S4B). Knockdown of glucose-6-phosphate isomerase (GPI), which separates G6P from glycolysis, also left HKDC1 intact in glucose-replete cells at 24 and 48 hours and did not preserve it in glucose-deprived cells (Fig. 4F). HKDC1 stability is thus separable from glycolytic flux, and diversion of G6P from glycolysis is not enough to stabilize it when glucose is absent.

### The oxidative PPP, at the G6PD-PGLS step, is required for HKDC1 stability

Mannose-6-phosphate (M6P) can reach 6-PGL by two routes. Phosphomannose isomerase (MPI) and GPI can convert it to G6P, which cytosolic G6PD then oxidizes. Alternatively, the ER-resident hexose-6-phosphate dehydrogenase (H6PDH), which accepts both M6P and G6P, can oxidize it directly. In glucose-starved cells given mannose, knockdown of H6PDH abolished the rescue of HKDC1 (Fig. 5A), whereas knockdown of MPI did not (Supplementary Fig. S4E). Together with the hexokinase requirement (Fig. 4), this makes generation of 6-PGL the metabolic event most closely associated with HKDC1 stabilization. We have not measured 6-PGL directly.

**Figure 5.**
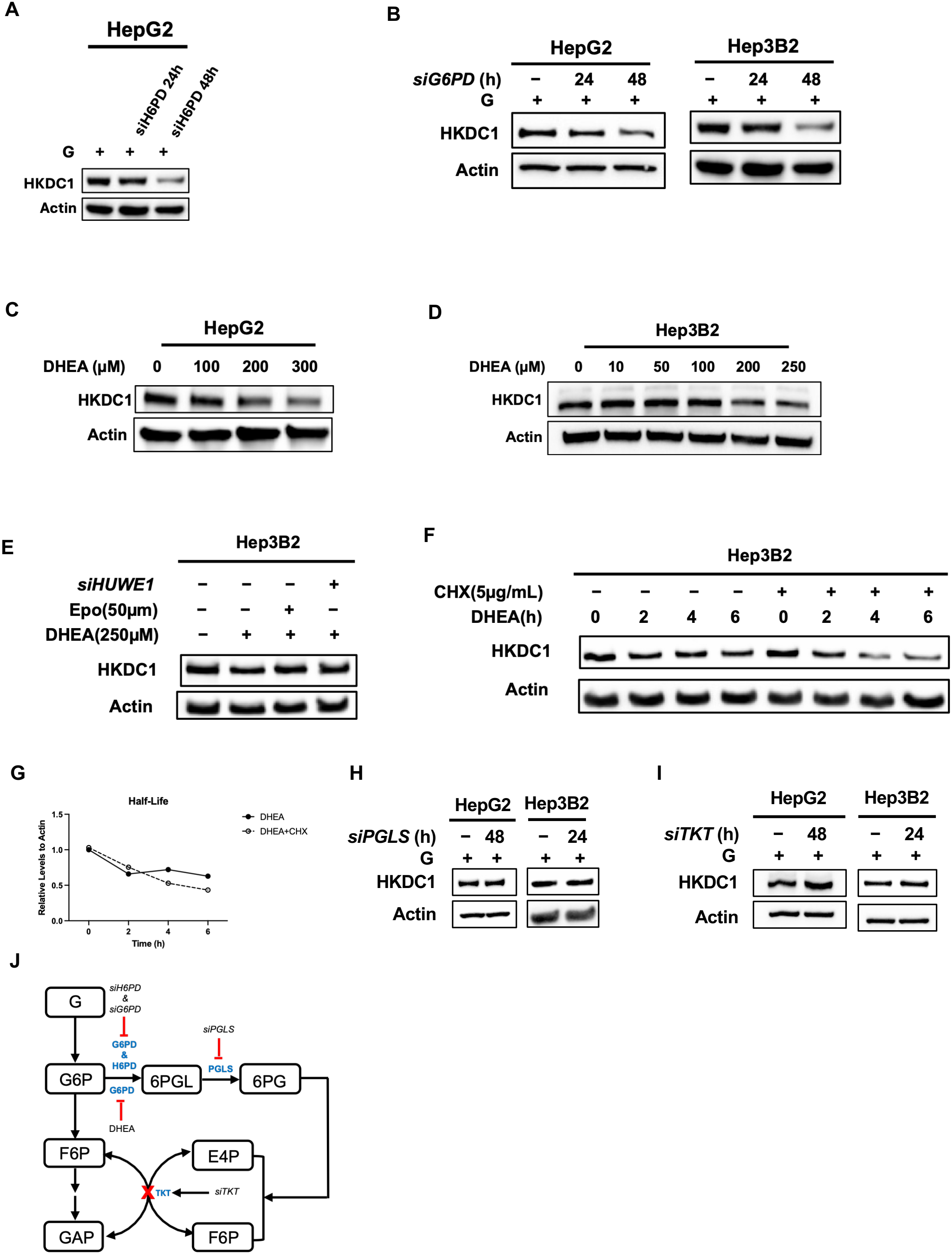
Oxidative PPP activity at the G6PD-PGLS step is required for HKDC1 stability. (A)HKDC1 in glucose-replete cells after H6PDH knockdown. (B) HKDC1 after G6PD knockdown in glucose-replete cells. (C,D) Dose-dependent loss of HKDC1 with DHEA(up to 300 µM) in HepG2 (C) and Hep3B2 (D) cells. (E) DHEA-induced HKDC1 loss with epoxomicin(50 µM) or HUWE1 knockdown. (F, G) Cycloheximide (50µg/mL) chase of HKDC1 with or without DHEA(250 µM) and its quantification (G, n=1). (H) HKDC1 under glucose withdrawal after PGLS knockdown. (I) HKDC1 after TKT knockdown. (J) schematic of the inhibition (Define doses(defined), n at least 1 and quantification (quantification added for halflife of HKDC1 treated with DHEA).)

We then manipulated the oxidative PPP in glucose-replete cells. Knockdown of G6PD destabilized HKDC1 even though glucose was plentiful (Fig. 5B; Supplementary Fig. S4F). The G6PD inhibitor dehydroepiandrosterone (DHEA) did the same in a dose-dependent manner in HepG2 and Hep3B2 cells (Fig. 5 C,D). DHEA-induced loss of HKDC1 was prevented by epoxomicin and by HUWE1 knockdown (Fig. 5E), which ties G6PD inhibition to the same ubiquitin-proteasome route seen in starvation. In a cycloheximide chase, DHEA shortened the half-life of HKDC1 to (DHEA half-life, h), similar to the effect of glucose withdrawal (Fig. 5F and 5G).

If 6-PGL is the relevant product, then removing the enzyme that consumes it should have the opposite effect. PGLS hydrolyzes 6-PGL to 6-phosphogluconate. PGLS knockdown preserved HKDC1 under glucose starvation (Fig. 5H; Supplementary Fig. S4G). This is what one would expect if 6-PGL accumulates when PGLS is lost, but it also implies that some substrate still reaches G6PD in the absence of extracellular glucose, and we did not measure 6-PGL. Inhibition of transketolase (TKT), which acts in the non-oxidative branch downstream of ribulose-5-phosphate, had no effect on HKDC1 (Fig. 5I; Supplementary Fig. S4H). The requirement therefore maps to the G6PD-to-PGLS segment of the oxidative arm.

Gao and colleagues showed that γ-6-PGL binds Src and inhibits PP2A, thereby contributing to AMPK activation (11), so we tested whether HKDC1 stabilization uses that route. Neither AMPK knockdown nor BAY-3827 rescued HKDC1 under starvation (Supplementary Fig. S3F,G). Inhibiting LKB1 also had no effect, although it suppressed AMPK phosphorylation at Thr172 as expected (Supplementary Fig. S5A,B). The LKB1-AMPK-PP2A axis does not appear to carry the signal in this setting. HKDC1 is associated with the ER membrane in addition to mitochondria, and H6PDH is an ER enzyme, so local 6-PGL production could matter. We have no data that address this.

We also asked whether HKDC1 levels feed back on PPP metabolites. In Huh7 cells with or without HKDC1 overexpression, and in Hep3B2 cells with or without HKDC1 knockdown, targeted metabolomics showed modest changes in non-oxidative PPP intermediates (Supplementary Fig. S5C). HKDC1 overexpression raised sedoheptulose-7-phosphate (S7P) without a significant change in erythrose-4-phosphate (E4P), 6-phosphogluconate or ribose-5-phosphate/ribulose-5-phosphate. HKDC1 knockdown in Hep3B2 cells raised E4P and left S7P and the oxidative-arm metabolites unchanged. 6-PGL was detected in Hep3B2 cells, where HKDC1 knockdown did not change it, and was not detected in Huh7 cells. The two systems differ, and steady-state pool sizes do not report flux, so we read these data as showing only that HKDC1 abundance is associated with changes in some PPP intermediates.

### NADPH depletion and ROS do not explain HKDC1 loss

Because G6PD inhibition lowers both 6-PGL and NADPH, we asked whether NADPH loss or oxidative stress, rather than 6-PGL, could account for the phenotype. During glucose withdrawal, the NADPH/NADP^+^ ratio fell at 4 and 6 hours in Hep3B2 cells and at 2, 4 and 6 hours in HepG2 cells (Fig. 6A), so NADPH availability does decline within the window of HKDC1 loss. In glucose-replete cells, DHEA, which destabilizes HKDC1 (Fig. 5C), did not significantly change the NADPH/NADP^+^ ratio in either line, although Hep3B2 cells trended lower (Fig. 6B). HKDC1 can therefore be lost without a significant fall in the ratio.

**Figure 6.**
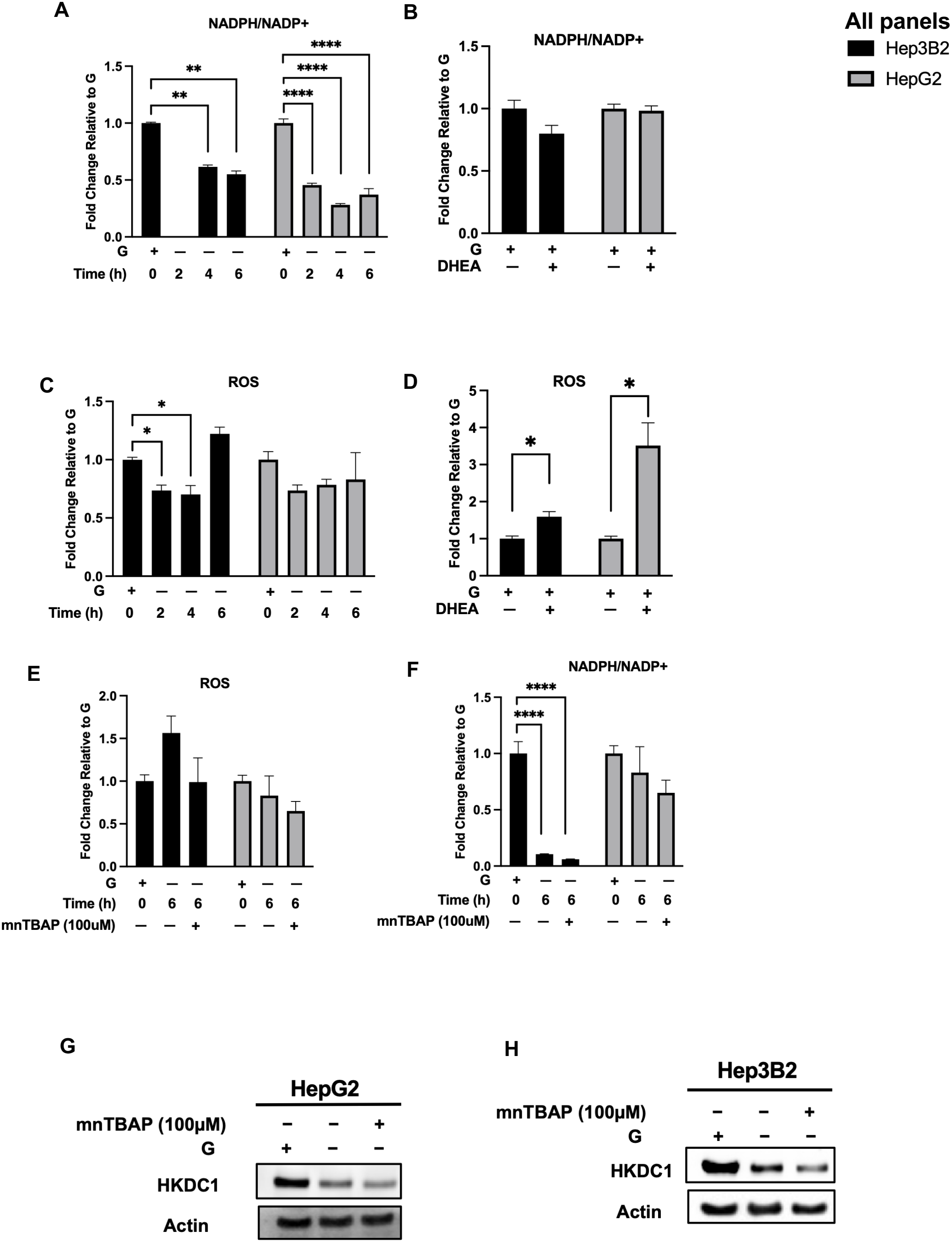
NADPH depletion and ROS do not account for HKDC1 loss. (A) NADPH/NADP^+^ ratio in Hep3B2 and HepG2 cells during glucose withdrawal (n=3). (B) NADPH/NADP^+^ ratio in glucose-replete cells treated with DHEA (n=3). (C) NADPH/NADP^+^ ratio in glucose-deprived cells with or without mnTBAP(n=3). (D) Cellular ROS during glucose withdrawal(n=3). (E) ROS in glucose-replete cells treated with DHEA(n=3). (F) ROS in glucose-deprived cells with or without mnTBAP(n=3). (G,H) HKDC1 protein in glucose-deprived HepG2 (G) and Hep3B2 (H) cells treated with mnTBAP. Data were analyzed by one-way ANOVA with Tukey correction for 6A, 6B, 6C, 6E and 6F and Student’s t test for 6B and 6D. *p < 0.05; **p < 0.01; ****p < 0.0001. Black bar = Hep3B2, gray bar = HepG2. G =glucose.

ROS did not rise during the first 4 hours of starvation. In Hep3B2 cells it dipped at 2 and 4 hours and was not different from baseline at 6 hours, and in HepG2 cells it did not change significantly at any time (Fig. 6D). HKDC1 turnover is already accelerated by 1 to 2 hours (Fig. 2; Supplementary Fig. S2A,B), well before any change in ROS. DHEA, in contrast, raised ROS in both lines (Fig. 6E). To test whether ROS contributes to HKDC1 loss, we treated glucose-deprived cells with the superoxide dismutase mimetic mnTBAP. It lowered ROS modestly in both lines, but the change was not statistically significant (Fig. 6F), and it did not significantly change NADPH/NADP^+^ (Fig. 6C). mnTBAP did not rescue HKDC1 in either cell line (Fig. 6G,H).

Across the two perturbations, glucose withdrawal lowered NADPH/NADP^+^ without raising ROS, whereas DHEA raised ROS without a significant fall in NADPH/NADP^+^. HKDC1 was lost in both. Neither readout follows HKDC1 loss, and scavenging ROS did not prevent it. What the two conditions share is reduced flux through G6PD, which is compatible with a signal that depends on oxidative PPP output, such as 6-PGL, rather than on redox state. Because mnTBAP changed ROS only slightly, this part of the argument rests more on the dissociation between NADPH, ROS and HKDC1 than on the scavenger experiment.

## Discussion

HKDC1 is nearly absent from normal hepatocytes but induced across the MASLD-MASH-HCC spectrum, so the question of what sets its protein level in tumor cells matters. In the HCC lines studied here, the answer is that HKDC1 is held in place by ongoing glucose metabolism and not by glucose itself. Removing glucose cuts its half-life from more than 9 hours to under 2 without a change in mRNA, and the loss is blocked by proteasome inhibitors but not by inhibitors of autophagy. The ligase HUWE1 is enriched in the HKDC1 interactome during starvation, and depleting or inhibiting it restores part of the protein and reduces ubiquitin conjugation. The stabilizing input comes from the oxidative arm of the pentose phosphate pathway. Blocking G6PD destabilizes HKDC1 while glucose is present, blocking PGLS preserves it while glucose is absent, and blocking TKT does neither.

These results differ from the glucose-sensor model that Liu and colleagues described in lung cancer (9). In their model, a C-terminal sensing region in which Ser896 influences Lys620 ubiquitination ties HKDC1 stability to glucose occupancy, and 2-DG was sufficient to prevent degradation in A549 cells. In HepG2 and Hep3B2 cells 2-DG did not preserve HKDC1. Rescue required a hexose that can be taken through to 6-PGL. Mannose worked, fructose and galactose did not, and the mannose effect was lost when hexokinase activity or H6PDH was blocked. GCK could stand in for HK2, so the reaction matters more than the isoform. The simplest reading is that occupancy suffices in A549 cells while metabolism is required in the HCC lines we tested. We did not run 2-DG in lung cancer lines alongside HepG2, and differences in dose, timing or detection between the two studies cannot be excluded. The two mechanisms are also not mutually exclusive. Glucose-6-phosphate or a downstream metabolite could act on the same C-terminal region, a possibility our data neither support nor exclude. Cell-type differences are plausible on other grounds: glucose withdrawal reduced HKDC1 in lung, colorectal and AsPC-1 cells but not in five breast lines or in MIA PaCa-2 and Panc-1 cells, so whatever couples metabolism to HKDC1 turnover is not universal.

HUWE1 was the only E3 ligase in the interactome to survive multiple-testing correction, and its depletion or inhibition moved HKDC1 in the expected direction. It is not the whole answer. Knockdown and inhibition each returned HKDC1 to about half its glucose-replete level. Knockdown reached roughly 90% at the mRNA level in HepG2 but only about 45% in Hep3B2, and we did not measure HUWE1 protein. The partial rescue may therefore reflect incomplete depletion, a second ligase, or both. Available HUWE1 inhibitors are not selective, so we treat the pharmacology as supportive and not decisive. HUWE1 is also a recurrent contaminant in affinity purification. The functional data argue against an artifact, but reciprocal immunoprecipitation of endogenous proteins would settle the point and is the first experiment we plan. We also tested the mitochondrial deubiquitinase USP30 and found no effect, but this addresses one candidate among many, and a change in deubiquitinase activity cannot be ruled out.

Three observations point to 6-PGL. Removing the enzyme that makes it destabilizes HKDC1 in the presence of glucose. Removing the enzyme that consumes it preserves HKDC1 without glucose. Blocking the pathway one step further along, at TKT, does neither. Mannose, which can reach 6-PGL through H6PDH without passing through GPI, rescues HKDC1, and that rescue depends on H6PDH. The direction of the PGLS result agrees with what Gao and colleagues found, that G6PD knockdown lowers and PGLS knockdown raises 6-PGL (11). We did not measure 6-PGL, and this is the main gap in our argument. The lactone hydrolyzes spontaneously in water, which makes it hard to quantify and impractical to add back to cells, so the usual sufficiency experiment is not straightforward. Until it is measured, 6-PGL should be read as the leading candidate and not as an established signal. The PGLS result also raises a question we cannot yet answer. If PGLS knockdown preserves HKDC1 in glucose-free medium, enough substrate must still reach G6PD to keep 6-PGL available, perhaps from glycogen or another intracellular source, and the size of that pool is unknown. It is equally possible that the relevant signal is flux through the step and not the metabolite, and our data cannot separate the two.

G6PD inhibition lowers NADPH and raises ROS, so we considered whether either could account for the phenotype. Neither follows HKDC1 loss. NADPH/NADP^+^ fell during glucose withdrawal without a rise in ROS, whereas DHEA raised ROS without a significant fall in NADPH/NADP^+^, and HKDC1 was lost in both settings. The ROS scavenger mnTBAP did not rescue the protein, but it lowered ROS only slightly in these cells, so that experiment is weaker than we would like. We also cannot exclude effects of NADPH that are too local or too brief for whole-cell measurements to capture.

Several limitations constrain how far these results can be taken. All of the work was done in cultured cell lines, with no animal or patient material, so we cannot say whether PPP flux sets HKDC1 levels in tumors. Several tools are imperfect. DHEA inhibits G6PD but has other activities, 3-BP and iodoacetamide are broadly reactive, and prolonged proteasome inhibition is a stress in its own right. Rescue was judged by immunoblot, which is semiquantitative. Our ubiquitination data show increased ubiquitin conjugation to HKDC1 under starvation, but the signal did not resolve as a ladder, so we cannot say what kind of chains are involved, and we did not map the modified lysines or test whether Lys620 is involved. We also do not know how the signal reaches HKDC1. The protein sits on the outer mitochondrial membrane and associates with the ER, and H6PDH is an ER enzyme, so local production of 6-PGL is an appealing idea, but we have no evidence for a binding site, a modification or a conformational change in HKDC1.

If HKDC1 abundance depends on oxidative PPP flux, agents that lower that flux would be expected to reduce HKDC1 in tumors that express it, and G6PD is already of interest as a metabolic target in HCC (10). The same dependence argues for caution when HKDC1 staining in tissue is interpreted, since the level will reflect recent metabolic history as well as transcription. The immediate priorities are to measure 6-PGL directly, to confirm the HUWE1-HKDC1 interaction by reciprocal immunoprecipitation, to establish how much of the starvation response HUWE1 accounts for, and to test whether the pathway operates in vivo.

## Methods

### Cell lines and culture

HepG2, Hep3B2, Huh7 and SNU475 hepatocellular carcinoma cells, and the lung, colorectal, pancreatic and breast cancer lines listed in Supplementary Fig. S1C, were obtained from ATCC and authenticated by Short tandem repeat profiling. Cells were tested for mycoplasma every 3 month. HepG2 and Hep3B2 were maintained in DMEM containing 25 mM glucose, Huh7 DMEM with 5.5mM glucose, and SNU475 with RPMI 11mM glucse, supplemented with 10% fetal bovine serum (sigma, F0926) and 10000 units Penicillin and 10mg/mL streptomycin at 37 °C in 5% CO₂. For glucose titration, cells were grown for 48 hours in DMEM containing 2, 5, 10 or 25 mM glucose. For glucose withdrawal, cells were washed twice with PBS and incubated in glucose-free DMEM supplemented with dialyzed serum(sigma, F0392) for the times indicated. For restoration experiments, cells starved for 6 hours were returned to DMEM containing the indicated glucose concentrations for 16 hours. Viability was measured by MTT assay. Alternative sugars and metabolites (fructose 5mM, galactose 5mM, mannose 5mM, methyl pyruvate 5mM, cell-permeable α-ketoglutarate 100µM) were added to glucose-free medium.

### Reagents and inhibitors

Cycloheximide (50 µg/mL, Thermo Fisher, 357420010), MG132 (10 and 20 µM, MedChemExpress, HY-13259), bortezomib (100 and 300 µM, AmBeed, A385479), epoxomicin (50 µM, MedChemExpress, HY-13821), Wortmannin (10 µM, Sigma Aldrich, W3144), bafilomycin A1 (1 µM, Sigma Aldrich, SML1661), Chloroquine (5 µM, MedChemExpress, HY-17589A), MK2206 (10 and 20 µM, Selleckchem, S1078), Torin1 (250nM, Cayman Chmical, 10997), BAY-3827 (10 and 20 µM, Sigma Aldrich, SML3795), fasentin (50 µM, Sigma Aldrich, F5557), 2-deoxyglucose (5mM, Sigma Aldrich, 25972-M), 3-bromopyruvate (50 and 100 µM, MedChemExpress, HY-19992), iodoacetamide (50 µM, Sigma Aldrich, 57858), dehydroepiandrosterone (DHEA) (up to 300 µM, Chem-Impex, 21923), mnTBAP (100 µM, Sigma Aldrich, 475870), and inhibitors of HUWE1 inhibitor BI8622 (40 µM, Sigma Aldrich, SML3148), USP30 inhibitor USP30-IN-1 (1 µM, Sigma Aldrich, SML4417), LKB1 inhibitor Pim1/AKK1-IN-1 (0.5 and 1 µM, MedChemExpress, HY-10371), PERK inhibitor GSK 2606414 (1 µM, EMD Millipore Corp, 516535), and PERK activator(5 µM, EMD Millipore Corp, 5.31551.0001were obtained. Vehicle controls were matched to each treatment.

### Plasmids, siRNA and transfection

FLAG-HKDC1(Vector Builder, VB251203-1851vwk), HA-ubiquitin(plasmid box does not have this plasmid), Myc-ubiquitin(Vector Builder, VB220308-1132bzb) and GCK (a gift from Dr. Nissim Hay) expression constructs were used. Cells were transfected with siRNAs targeting HUWE1(Sigma Aldrich, SASI_Hs02_00358777), HK2(Sigma Aldrich, SASI_Hs01_00080105/HK2), HKDC1(Sigma Aldrich, SASI_Hs01_0035-7839 and SASI_Hs01_0021-3759), GPI(Sigma Aldrich, SASI_HS01_0018-3220/GPI), G6PD(Eupheria Biotech, EHU084001), PGLS(Eupheria Biotech, EHU032241), H6PD(Eupheria Biotech, EHU043351), MPI(Sigma Aldrich, SASI_HS01_0012-5121/MPI), AMPK (PRKAA1/PRKAA2)( Sigma Aldrich, SASI_HS01_0009-2446/PRKAA1) or with non-targeting control siRNA (Sigma Aldrich, SIC002-1NMOL) at 200 nM using Lipofectamine RNAiMAX(Thermo Fisher, 13778075), and were analyzed jafter transfection. Plasmids were transfected using Lipofectamine 3000(Thermo Fisher, L3000008).

### Immunoblotting and antibodies

Cells were lysed in 50 mM Tris-HCl (pH 7.4), 100 mM NaCl, 1 mM EDTA, 1 mM EGTA and 1% Triton X-100 containing protease and phosphatase inhibitors. Proteins were resolved by SDS-PAGE and transferred to 0.45 μm nitrocellulose membranes. Membranes were probed with antibodies against HKDC1 (Abcam, ab228729, 1:1000), HK2 (Cell Signaling Technology [CST], 2867S, 1:1000), HUWE1(Proteintech, 19430-1-AP, 1:1000), AMPKα (CST, 2532S, 1:1000), phospho-AMPKα Thr172 (CST, 2535T, 1:1000), AKT (CST, 4691S, 1:1000), phospho-AKT Ser473 (CST, 4060S, 1:1000), phospho-GSK3β Ser9 (CST, 5558T, 1:1000), mTOR (CST, 2983T, 1:1000), phospho-mTOR Ser2448 (CST, 5536T, 1:1000), phospho-S6 Ser235/236 (CST, 2211, 1:1000), PERK (CST, 3192S, 1:1000), ATF4 (CST, 11815S, 1:1000), CHOP (CST, 2895T, 1:1000), LC3B (Novus Biologicals, NB600-1384, 1:1000), BiP (CST, 3177T, 1:1000), calnexin (CST, 2679T, 1:1000), ERO1-Lα (CST, 3264T, 1:1000), IRE1α (CST, 3294T, 1:1000), phospho-eIF2α Ser51 (CST, 3597S, 1:1000), ubiquitin (CST, 3936T, 1:1000), DYKDDDDK/Flag tag (CST, 13008T, 1:1000), Myc tag (CST, 2276S, 1:1000) and β-actin(Sigma Aldrich, A2228,1:10000) as the loading control. Bands were detected by using a ChemiDoc MP (Bio-rad) and quantified using Image Lab Ver 6.1 (Bio-Rad). Quantification is described in the figure legends.

### RNA analysis

Total RNA was isolated with the Aurum™ Total RNA Mini Kit (Bio-Rad, 7326820), reverse-transcribed with iScript™ Reverse Transcription Supermix for RT-qPCR (Bio-Rad, #1708840 for 25 reactions or 1708841), and analyzed by quantitative PCR with SsoAdvanced™ Universal SYBR^®^ Green Supermix (Bio-Rad, 1725271) using primers listed in Supplementary Table S[#]. Expression was normalized to human 18S ribosomal RNA by the ΔΔCt method.

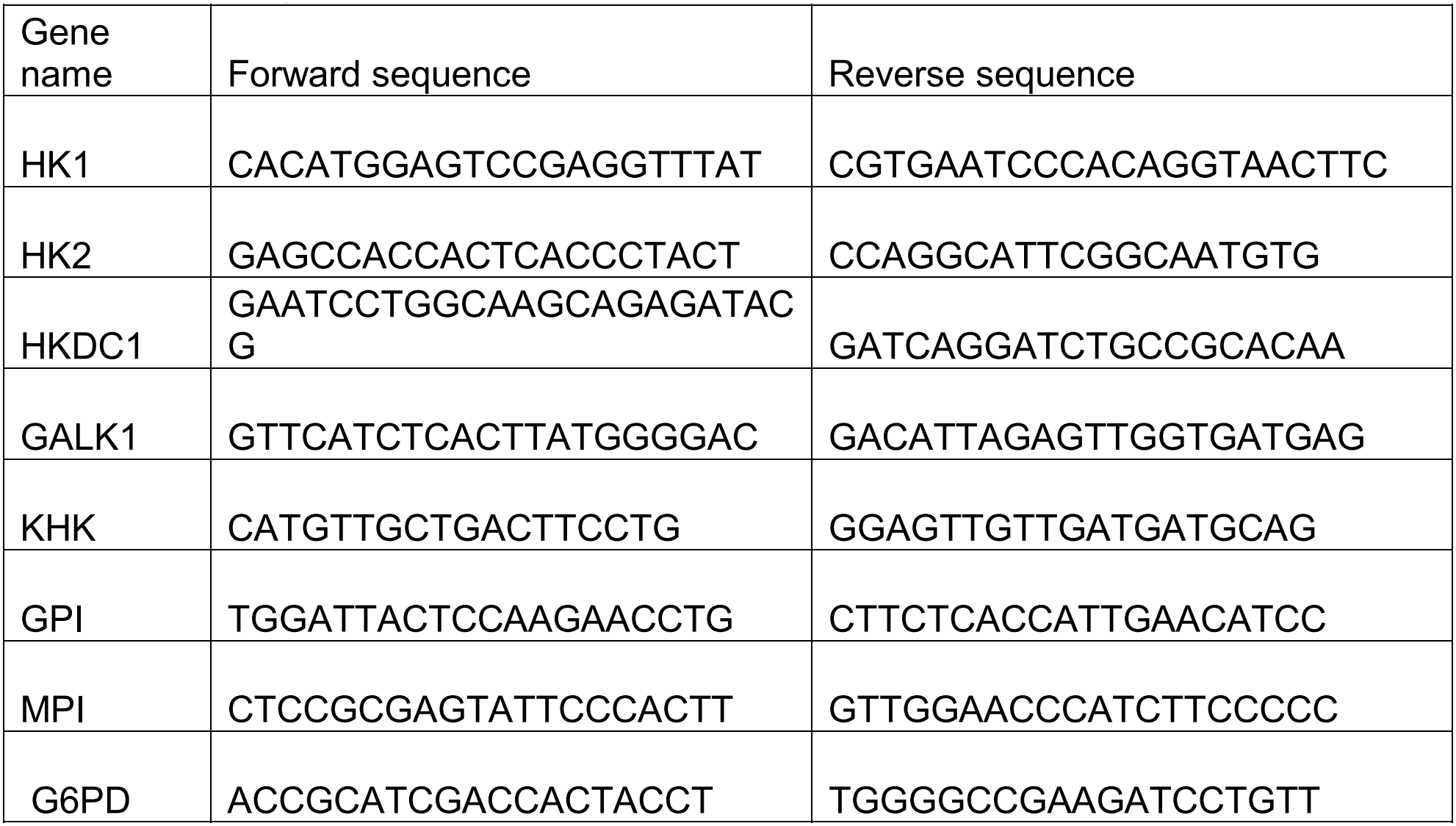
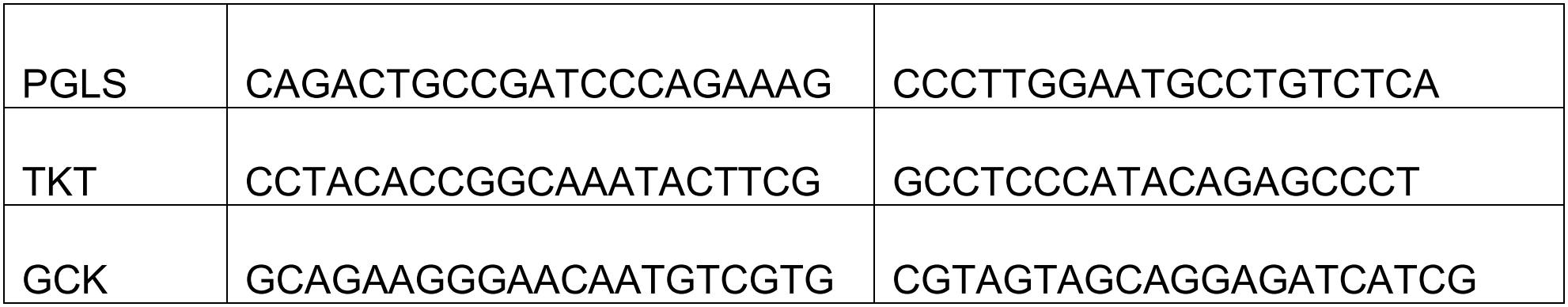

### Cycloheximide chase

Cells were treated with cycloheximide (50 µg/mL, Thermo Fisher, 357420010) in glucose-replete or glucose-free medium, or in glucose-replete medium containing DHEA, and harvested at the times indicated. HKDC1 was quantified relative to and normalized to time zero. Half-lives were estimated by as the time (h) corresponding to the intersection of the 50% protein level on the y-axis with the decay curve, projected onto the x-axis.

### Immunoprecipitation and ubiquitination assays

For endogenous ubiquitination (Fig. 2E), HepG2 cells were incubated with or without MG132 at 20 µM for 6 hours in glucose-replete or glucose-free medium, lysed in buffer containing 25mM, Tris pH7.4, 150mM NaCl, 1mM EDTA, 1%NP40, 5% glycerol, and HKDC1 was immunoprecipitated with (Abcam, ab228729) and protein A/G beads(Sigma Aldrich, LSKMAGAG02) before blotting for ubiquitin. For ubiquitination with tagged ubiquitin (Fig. 2F), cells were transfected with HA-ubiquitin before starvation, and HKDC1 immunoprecipitates were blotted with anti-HA. For the HUWE1 experiment (Fig. 3C), cells expressing Myc-ubiquitin were treated with epoxomicin (50 µM) and, where indicated, a HUWE1 inhibitor, in glucose-replete or glucose-free medium for 5h hours. Cells were lysed in 300 µL buffer containing 25mM, Tris pH7.4, 150mM NaCl, 1mM EDTA, 1%NP40, 5% glycerol with Deubiquitinase and protease inhibitor added, HKDC1 was immunoprecipitated, and Myc-ubiquitin conjugates were detected by immunoblotting.

### Co-immunoprecipitation and mass spectrometry

Huh7 cells expressing FLAG-HKDC1 were incubated in glucose-replete or glucose-free medium for (1) hour, lysed in buffer containing 25mM, Tris pH7.4, 150mM NaCl, 1mM EDTA, 0.25% CHAPS, 5% glycerol, and HKDC1 complexes were isolated on ANTI-FLAG® M2 Affinity Gel (Sigma, A2220) in biological triplicate. Eluted proteins were digested with Trypsin (Promega, cat. no. V5113) and analyzed by (Thermo Scientific Orbitrap Eclipse Tribrid mass spectrometer coupled to a Vanquish Neo UHPLC system, performed by the Wayne State University Proteomic core). Spectra were searching against the Human Uniprot FASTA database (downloaded March 30, 2021, 20,381 entries) with A false discovery rate (FDR) threshold of 1%. Abundance changes between conditions were tested by moderated t-tests (limma) with DEqMS peptide-count variance modeling. P values were adjusted for multiple comparisons by the Benjamini-Hochberg method, with significance defined as adjusted p < 0.05 and |log₂ fold change| ≥ 1.5. E3 ligases were annotated using (Human Uniprot FASTA database). Raw data have been deposited at (PRIDE accession, pending).

### Redox measurements

NADPH and NADP^+^ were measured with NAD/NADH-Glo™ and NADP/NADPH-Glo™ Assays(Promega, G9071) and are reported as the NADPH/NADP^+^ ratio. Cellular ROS were measured with Fluorometric Intracellular ROS Kit (Sigma Aldrich, MAK145) BioTek Synergy H1 and normalized to cell number. DHEA and mnTBAP treatment conditions are given in the figure legends.

### Targeted metabolomics

Huh7 cells with or without HKDC1 overexpression and Hep3B2 cells with or without HKDC1 knockdown were harvested by 80% (vol/vol) methanol (cooled to −80 °C) with 3 replicates. Pentose phosphate pathway intermediates were quantified. Metabolite levels were normalized to protein concentration.

### Statistics

Data are shown as mean ± SEM from (n) independent experiments unless stated otherwise. Comparisons were made with Student’s t test or ANOVA with post hoc test. P < 0.05 was considered significant. Immunoblots are representative of at least 3 independent experiments. For the mass spectrometry data, p values were corrected by the Benjamini-Hochberg procedure and adjusted p < 0.05 was considered significant.

## Declarations

### Author contributions

KX designed and performed experiments, analyzed, and interpreted the results, and wrote the manuscript with MWK. MWK is the principal investigator, designed the project, designed and performed experiments, analyzed, and interpreted the data, and wrote the manuscript.

### Funding

MWK is funded by DOD-CDMRP grants CA230221.

### Competing interests

The authors declare no competing interests.

### Data availability

Source data for all figures are available from the corresponding author on request. Mass spectrometry raw data will be deposited in (PRIDE, accession pending).

## Acknowledgments

We acknowledge the assistance of the Wayne State University Proteomics Core that is supported through NIH grants P30ES036084, P30CA022453, and S10OD030484. And northwestern metabolic core.

## Supplementary information

Fig. S1. (A) Hexokinase isoform expression in HCC cell lines. (B) Cell viability during glucose withdrawal. (C) HKDC1 response to glucose withdrawal in lung, colorectal, pancreatic and breast cancer lines.

Fig. S2. (A,B) Cycloheximide chase in glucose-deprived cells. (C) Autophagy markers during glucose withdrawal. (D) Epoxomicin rescue of HKDC1 under starvation. (E) Effect of a USP30 inhibitor on HKDC1 under starvation.

Fig. S3. (A) ER stress markers during starvation. (B) PERK inhibition and activation. (C) AKT and mTOR signaling time course. (D) MK2206 and Torin1. (E) AMPK activation time course. (F,G) AMPK knockdown and BAY-3827.

Fig. S4. (A) Fasentin. (B) Iodoacetamide. (C) KHK and GALK1 expression. (D) 3-BP with mannose. (E) MPI knockdown with mannose. (F) G6PD knockdown, additional data. (G) PGLS knockdown, additional data. (H) TKT inhibition, additional data.

Fig. S5. (A,B) LKB1 inhibition and phospho-AMPK. (C) Targeted metabolomics of PPP intermediates after HKDC1 overexpression (Huh7) or knockdown (Hep3B2).

Table S1. HKDC1 interactome by mass spectrometry, glucose-replete versus glucose-deprived, with Benjamini-Hochberg-adjusted p values.

## Notes

### Competing Interest Statement

The authors have declared no competing interest.

