## Supplementary material for "Oxidative pentose phosphate pathway flux sustains HKDC1 protein stability in hepatocellular carcinoma cells": Suppl

### Supplementary Fig S1

**A**

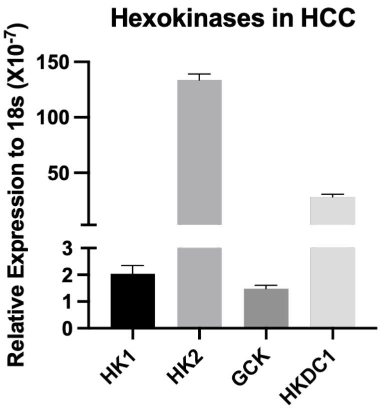


**B**

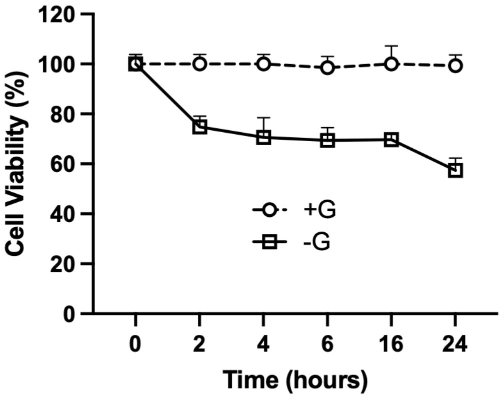


**C**

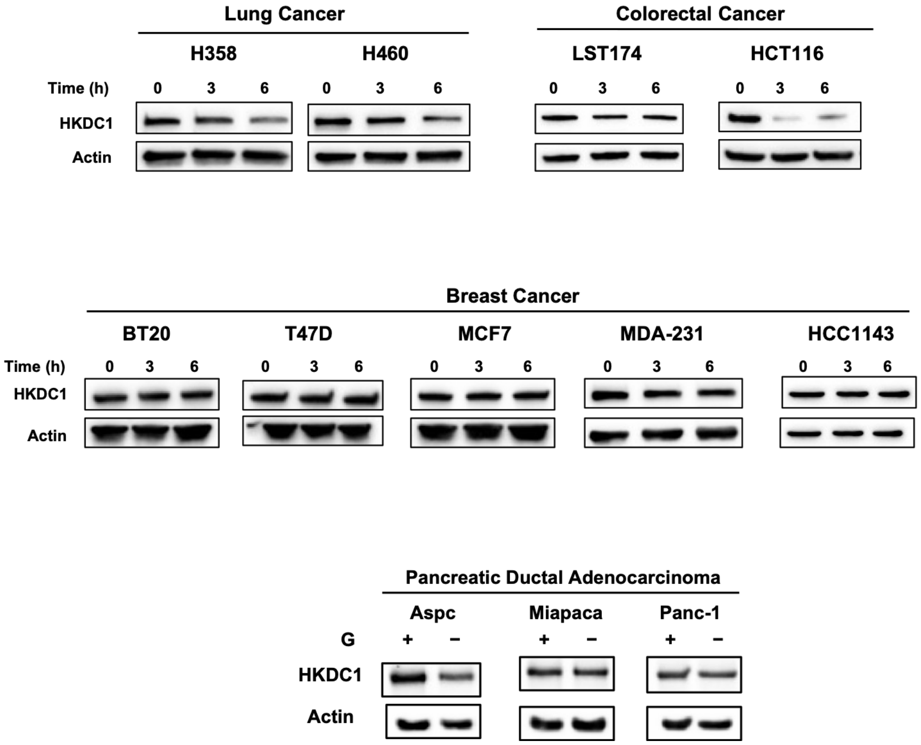

### Supplementary Fig S2

**A**

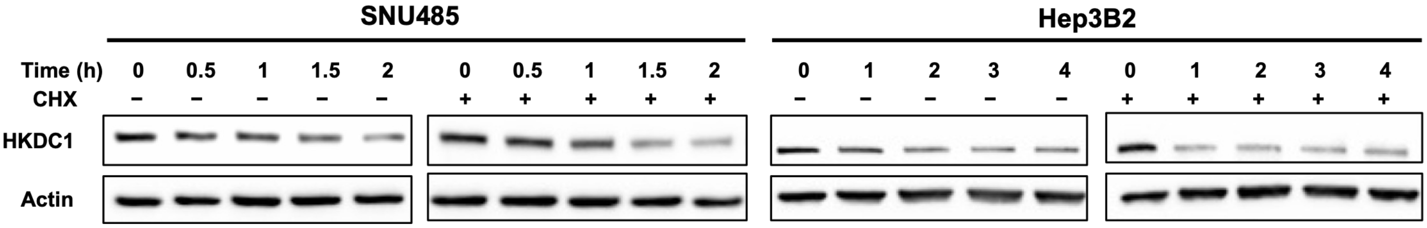


**B**

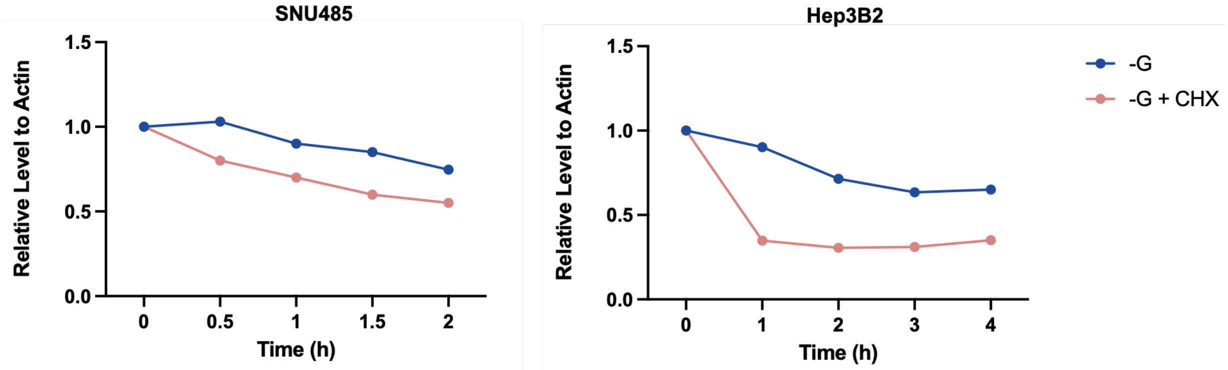


**C**

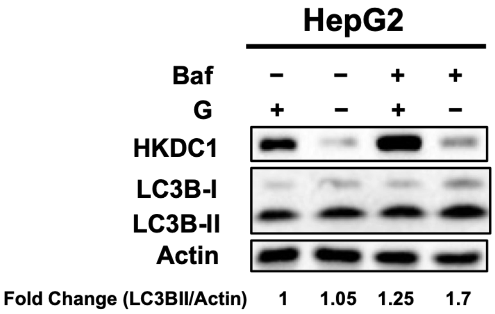


**D**

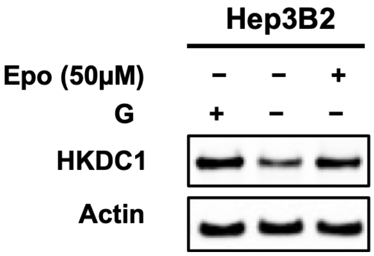


**E**

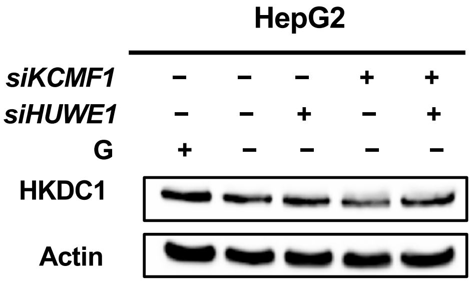


**F**

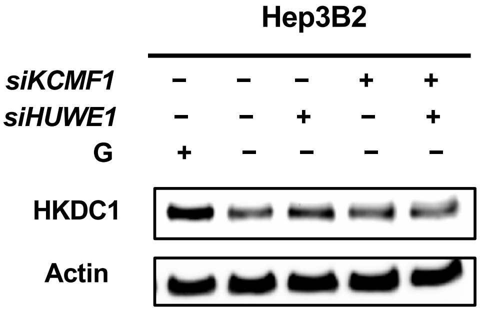

### Supplementary Fig S3

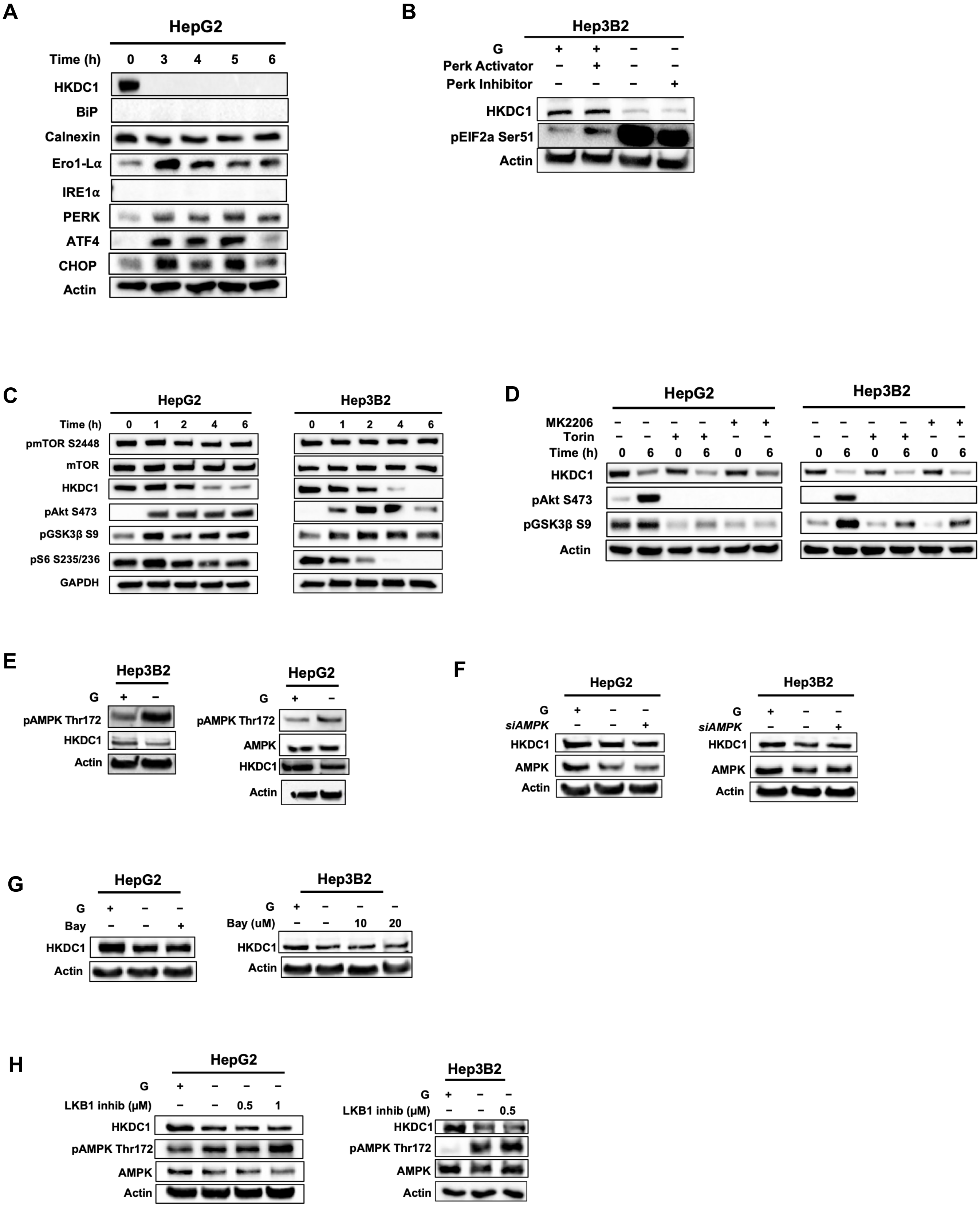

### Supplementary Fig S4

**A**

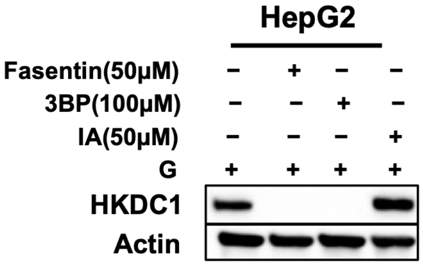


**B**

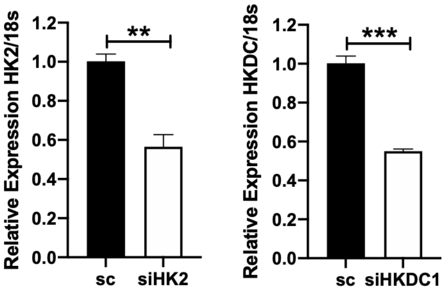


**C**

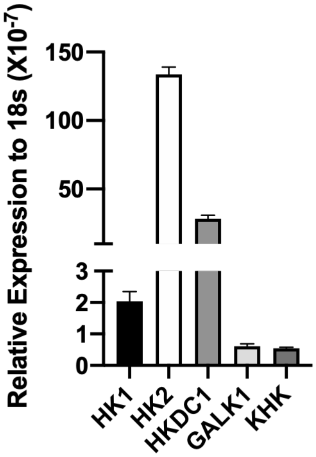


**D**

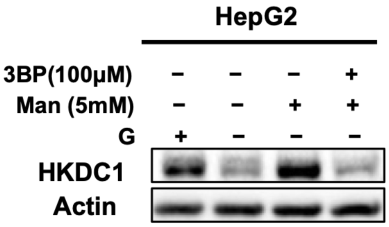


**E**

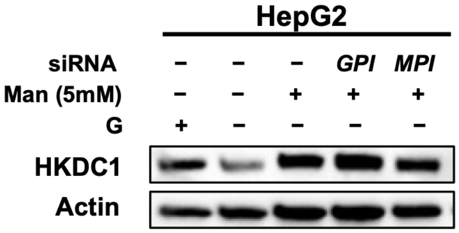


**F**

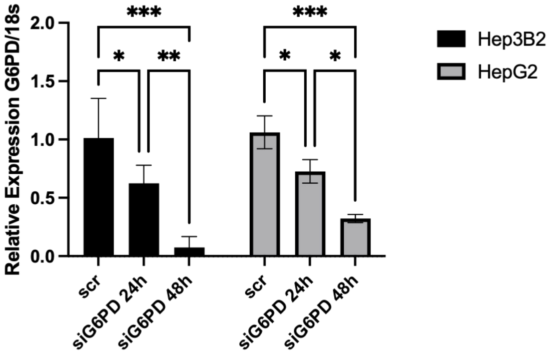


**G**

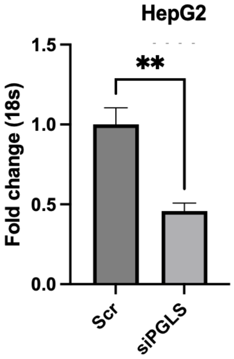


**H**

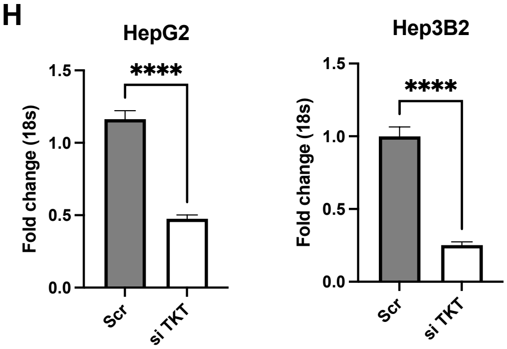

### Supplementary Fig S5

**A**

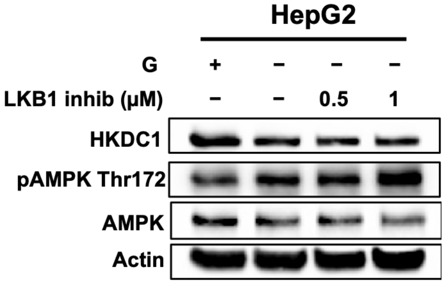



**B**

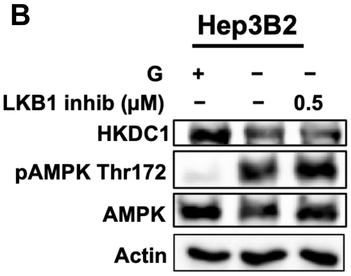



**C**

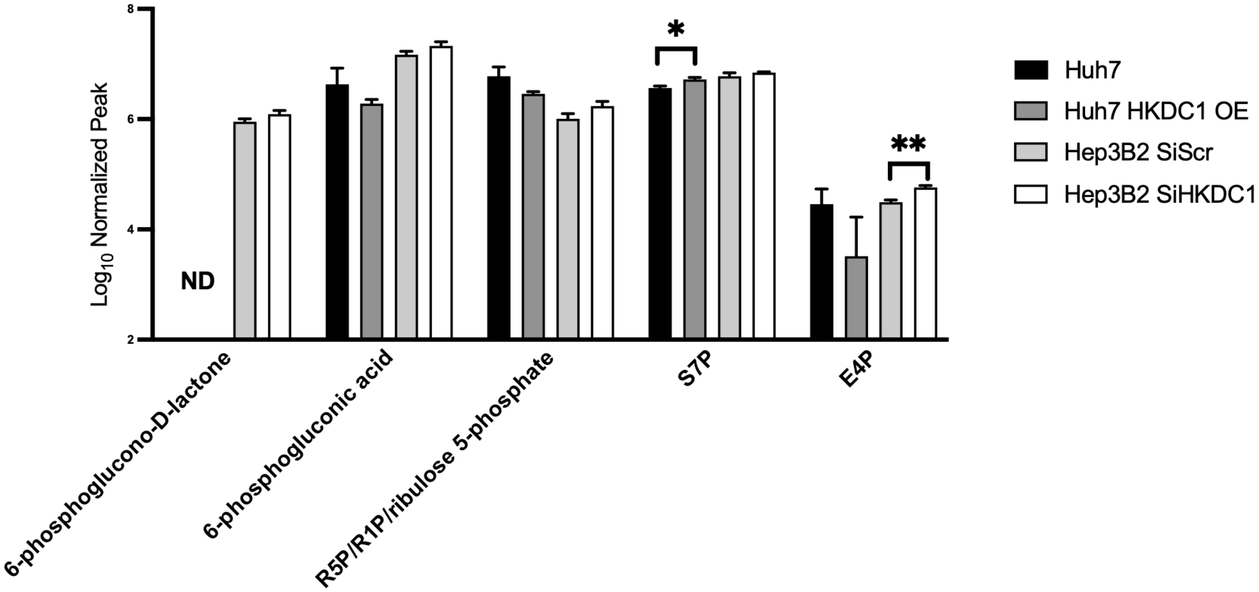

### Supplementary Table S1. Differential enrichment of E3 ubiquitin-protein ligases in the HKDC1 interactome under glucose deprivation.

| Gene | Number of Peptides | logFC | FC (-G/+G) | P value | adj.p value |
|---|---|---|---|---|---|
| HKDC1 | 277 | -0.83 | 0.56 | 4.03E-03 | 9.75E-02 |
| HUWE1 | 145 | 1.15 | 2.22 | 8.96E-04 | 3.81E-02 |
| RANBP2 | 115 | -0.44 | 0.74 | 1.18E-01 | 5.10E-01 |
| UBR5 | 80 | -1.41 | 0.38 | 1.87E-03 | 6.07E-02 |
| TRIM25 | 76 | 0.16 | 1.12 | 3.77E-01 | 7.03E-01 |
| TRIM71 | 43 | -0.53 | 0.69 | 8.96E-02 | 4.60E-01 |
| TRIM56 | 25 | -0.08 | 0.95 | 9.21E-01 | 9.78E-01 |
| UBR4 | 24 | 0.50 | 1.41 | 3.30E-02 | 3.21E-01 |
| UFL1 | 17 | 0.18 | 1.13 | 3.01E-01 | 6.69E-01 |
| TRIM21 | 10 | -0.52 | 0.70 | 3.93E-01 | 7.14E-01 |
| TRIP12 | 7 | 1.70 | 3.26 | 3.18E-01 | 6.79E-01 |
| SMURF1 | 7 | -0.18 | 0.88 | 3.15E-01 | 6.77E-01 |
| RNF213 | 7 | -0.39 | 0.76 | 4.25E-01 | 7.35E-01 |
| ZFP91 | 5 | -0.22 | 0.86 | 4.31E-01 | 7.40E-01 |
| RNF2 | 2 | 0.02 | 1.01 | 9.55E-01 | 9.90E-01 |
| HERC1 | 2 | -3.54 | 0.09 | 1.86E-01 | 6.21E-01 |
| RNF31 | 1 | 0.82 | 1.76 | 4.28E-03 | 9.99E-02 |
| DTX3L | 1 | -3.32 | 0.10 | 3.18E-01 | 6.79E-01 |

Co-immunoprecipitation-mass spectrometry analysis of the HKDC1 interactome (Flag-HKDC1 Huh7 cells, $n = 3$) comparing glucose-deprived to glucose-replete conditions. All detected E3 ubiquitin-protein ligases are listed; HUWE1 was the only ligase to remain significant after correction for multiple comparisons
